# Predicting the crystallinity dependence of the glass transition of structural proteins from network dynamics

**DOI:** 10.64898/2026.12.01.770661

**Authors:** Abdon Pena-Francesch, Huihun Jung, Tandac F. Guclu, Melik C. Demirel

## Abstract

Designing structural proteins requires control over when their molecular networks become mobile, yet the glass transition remains largely an experimentally determined property. Here we connect glass formation to the topology of a protein’s contact network, establishing a predictive route from molecular architecture to thermal properties. Using recombinant squid ring teeth protein from *Loligo vulgaris*, we show that processing-induced β-sheet formation controls both mechanical reinforcement and glass transition. Across films with approximately 35–56% β-sheet content, the glass transition temperature (*T*_g_) rises linearly from approximately 160 to 210 °C alongside an increase in glassy modulus. We explain this coupling through a framework that combines contact-topology-dependent residue fluctuations from a Gaussian network model with a vibrational localization relation for structural relaxation. With a single calibration constant, the framework reproduces calorimetric and dynamic mechanical measurements, accounts for the success of empirical mixing rules within the experimental range and retains physically meaningful behavior beyond it. Independent atomistic simulations of tandem-repeat assemblies spanning 12–65% β-sheet content support the mechanism: β-sheet enrichment stiffens the molecular network and suppresses the growth of residue fluctuations with temperature. These findings identify network-constrained molecular motion as the link between protein organization and glass formation, turning β-sheet architecture into a quantitative design variable for the thermal and mechanical performance of protein materials.

## Introduction

Many structural proteins such as silk, keratin, elastin and squid ring teeth are semicrystalline polymers: β-sheet nanocrystals act as physical cross-links embedded in a disordered amorphous matrix, and this two-phase architecture underlies their combination of stiffness, strength and toughness^1–3^. As in synthetic semicrystalline polymers, the glass transition of the amorphous phase determines the temperature and plasticity window over which it retains its stiffness^4^. Yet for protein materials *T*_g_ is almost always reported as the measured outcome of a particular sequence and process, not as a property specified in advance. Therefore, designing a protein material for a target processing and use temperature still largely relies on trial and error.

Squid ring teeth (SRT) proteins, which form the rigid rings inside the suckers of squid, are semicrystalline structural proteins with thermoplastic properties^5,6^. Their segmented copolymer sequences are built from tandem repeats of short Ala/Thr/Val/Ser/His-rich segments that assemble into β-sheets and Gly/Tyr/Leu-rich segments that remain disordered^5,7^. SRT proteins can be expressed recombinantly with a defined sequence and molecular weight, dissolved, solution-cast and thermally molded, and their β-sheet cross-links reform after processing, making them thermoplastic and recyclable^6,8,9^. Because the network architecture is encoded in the sequence and the degree of crystallinity can be tuned by processing, a single SRT protein allows tertiary and quaternary network topology to be varied at fixed chemistry.

What is missing is a predictive link from sequence and network topology to *T*_g_. In semicrystalline polymers, the amorphous fraction that undergoes the transition is interleaved with crystalline domains, and the measured *T*_g_ shifts systematically with the degree of crystallinity. Established descriptions of this shift are mixing rules: the Fox equation^10^ and the Gordon–Taylor relation^11^ express *T*_g_ as a weighted combination of the contributions of the two phases and reproduce data well where phase composition varies smoothly. For β-sheet proteins, however, they interpolate between pure-phase glass transitions that cannot be measured, and because they act on volume or mass fractions rather than on the arrangement of the chains, they cannot anticipate where a change in connectivity between crystalline domains alters the behavior of the amorphous phase between them. Group interaction modeling relates *T*_g_ to cohesive energy and skeletal degrees of freedom and captures hydration effects in silk^1,12^, but it is likewise insensitive to connectivity. Two independent lines of work suggest a structural and dynamical route instead. The first ties slow structural relaxation to the amplitude of fast vibrations: Hall and Wolynes related the structural relaxation time of a glass to the degree of vibrational localization^13^, and in proteins the growth of fast atomic fluctuations with temperature marks the dynamical transition^14^. The second computes that amplitude directly from coordinates: elastic network models predict residue fluctuations of folded proteins from contact topology alone^15–17^. These ideas have not previously been integrated to predict the bulk glass transition of a protein material.

Here we recombinantly expressed a single SRT protein, Lv18 (*Loligo vulgaris*, 18 kDa), in *E. coli*, purified it, cast it into films spanning 35–56% β-sheet crystallinity, and show that its *T*_g_ and glassy modulus rise systematically with crystallinity. We then build *T*_g_ from the local mobility encoded in a Gaussian network model (GNM) of the tandem-repeat network: the GNM furnishes the mean-square fluctuation of each residue, the localization relation converts it into a relaxation time, and *T*_g_ is the temperature at which that time reaches the laboratory scale. With one calibration constant the model reproduces calorimetric and mechanical *T*_g_, rationalises both the empirical linear *T*_g_–crystallinity law and the success of mixing rules inside the data window, and remains physical outside it. Molecular dynamics of atomistic tandem-repeat assemblies confirms, without reference to the measured *T*_g_, that β-sheet content lowers the network compliance that sets *T*_g_. Because the model requires only a contact map, it assigns *T*_g_ to such assemblies directly from their structure, providing a transferable rule linking protein architecture to the glass transition.

## Results

### Biomanufacturing of SRT proteins

Recombinant SRT was produced by the route summarised in **Fig. 1a**. SRT sequences were originally obtained by RNA-seq combined with proteomics^5^, an intron-free coding sequence was designed and cloned into an expression plasmid, and the protein was expressed in *E. coli* and purified (Methods). Among the *L. vulgaris* SRT proteins (**Fig. 1b**), the 18 kDa protein Lv18 was selected because its small size simplifies expression and purification, restricts the conformational space of each chain, and produces a sequence composed of relatively homogeneous segments. Lv18 was expressed in *E. coli* at 50 mg L^−1^ with 90% purity and migrates as a single band at 18 kDa, in contrast to the 15–60 kDa family of native SRT proteins (**Fig. 1c**). Its sequence contains six crystal-forming (Ala/Thr/Val/Ser/His-rich) segments with an average length of 10.3 ± 1.5 residues, separated by Gly-rich amorphous segments of 16.8 ± 3.1 residues and delimited by proline residues (**Fig. 1d**).

**Fig. 1.**
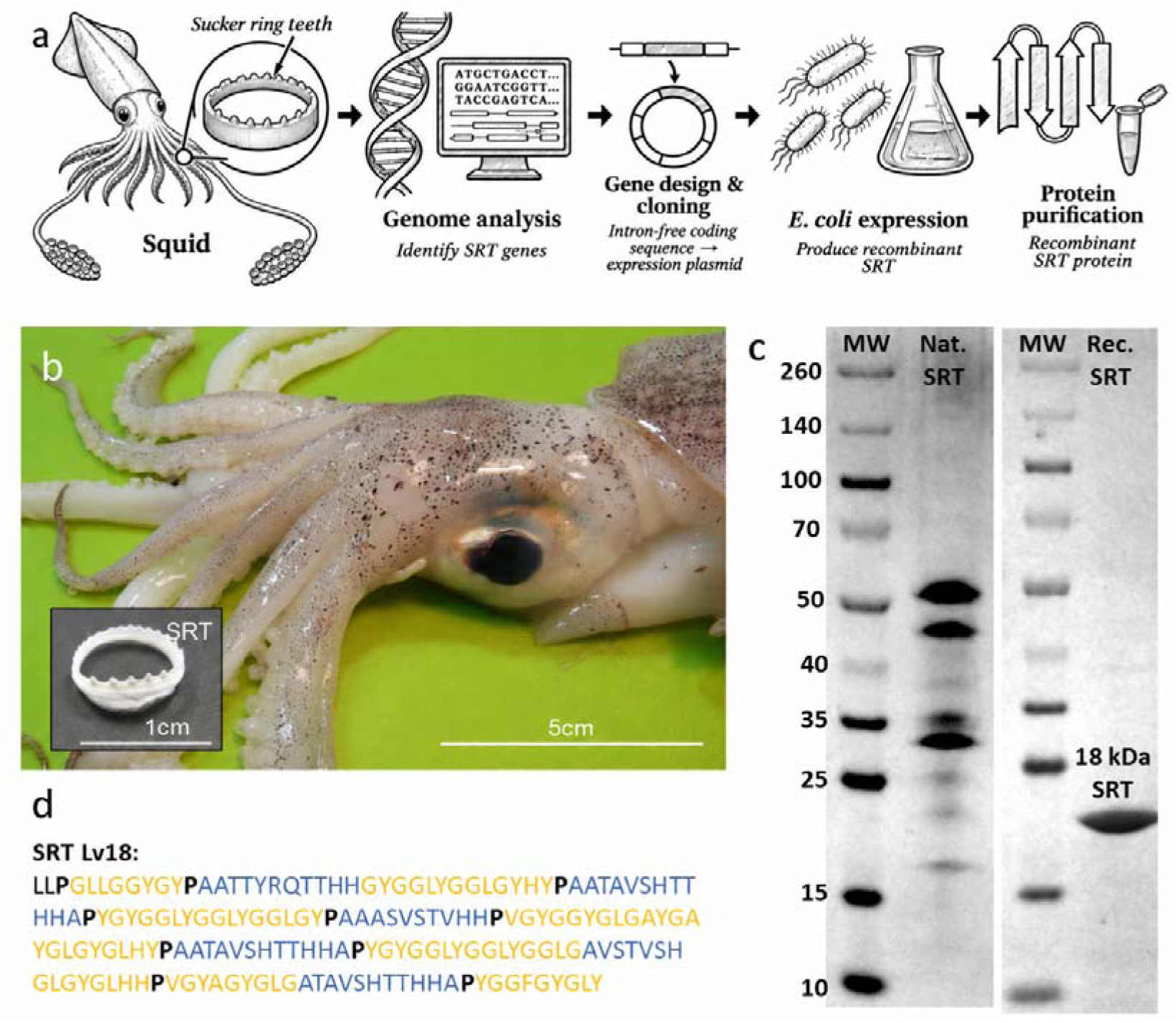
From squid to recombinant SRT protein. **a,** Workflow for recombinant SRT production: SRT genes are identified from squid sequence data, an intron-free coding sequence is designed and cloned into an expression plasmid, the protein is expressed in *Escherichia coli*, and recombinant SRT is purified. **b,** European common squid (*Loligo vulgaris*) and its native sucker ring teeth (SRT; inset). Scale bars, 5 cm and 1 cm (inset). **c,** SDS–PAGE of native SRT (a family of proteins in the 15–60 kDa range) and recombinant Lv18 (single protein of 18 kDa); MW, molecular-weight markers (kDa). **d,** Amino-acid sequence of Lv18; crystal-forming segments (Ala/Thr/Val/Ser/His-rich) in blue and disordered Gly-rich segments in yellow, separated by proline residues (black, bold).

### Protein processing and crystallinity control

SRT proteins are stabilized by β-sheets that act as physical cross-links and are not water-soluble, so lyophilized Lv18 was dissolved in hexafluoroisopropanol (HFIP), which disrupts the β-sheets. Films were then taken through a sequential processing chain—solvent casting, water washing, hot-water annealing (70 °C), compression molding (70 °C, 1 MPa, hydrated) and methanol immersion (24 h)—each step supplying additional solvent exchange, thermal energy or pressure (**Fig. 2a**). Because the β-sheet cross-links are physical, material from any point in the chain can be redissolved in HFIP and reprocessed.

**Fig. 2.**
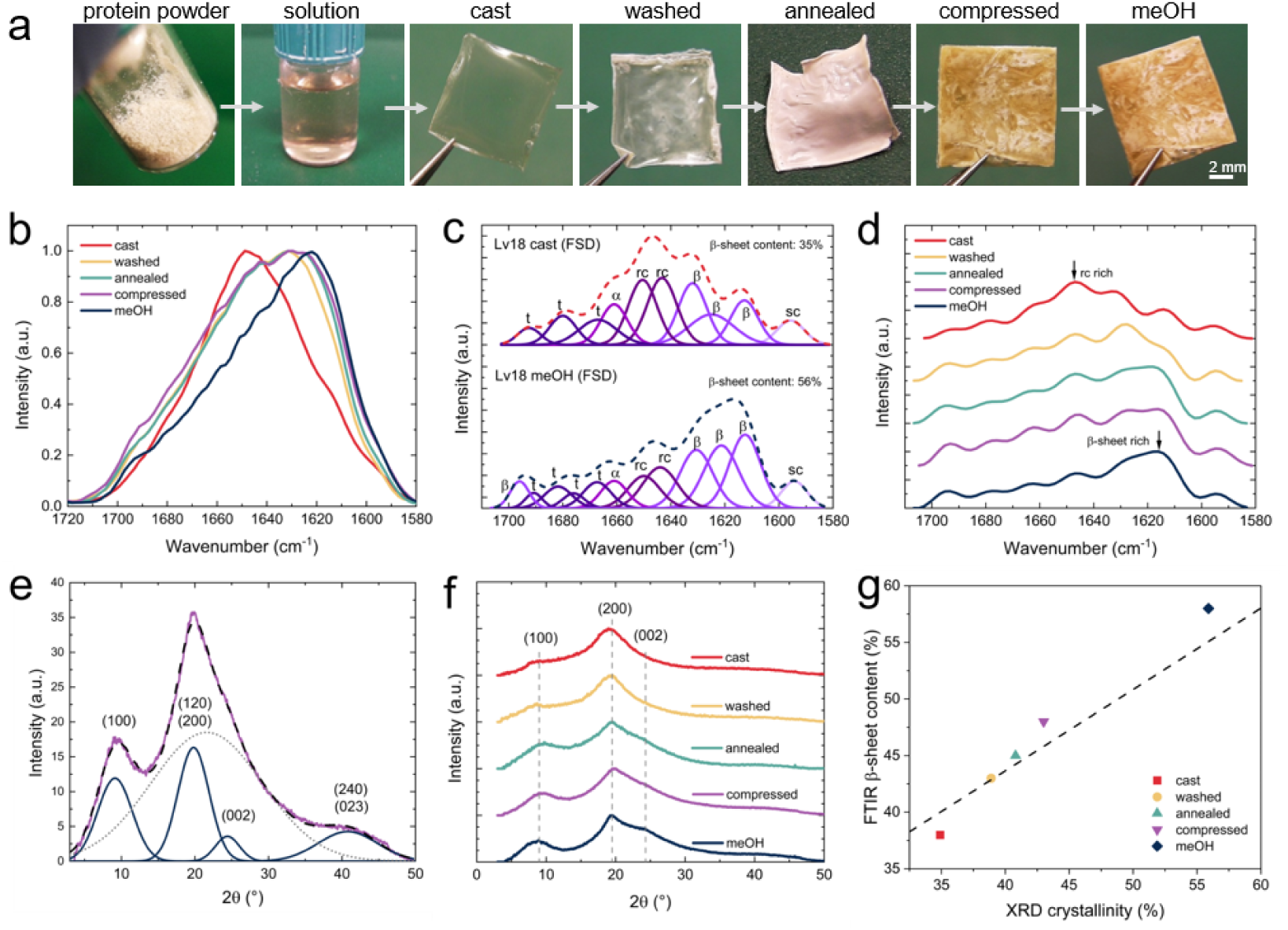
Processing programs the crystallinity of recombinant SRT. **a,** Processing chain of Lv18 from lyophilised powder through HFIP solution, cast, washed, annealed, compressed and methanol-treated (MeOH) films. **b,** Amide I FTIR spectra at each stage; the band shifts progressively towards the β-sheet region (∼1620 cm^−1^). **c,** Band fitting of Fourier self-deconvoluted (FSD) spectra for cast (lowest β-sheet content) and MeOH (highest) Lv18; bands assigned to side chains (sc), β-sheet (β), α-helix (α), random coil (rc) and turns (t) as in Supplementary Table 1. **d,** Deconvoluted spectra; the maximum shifts from the random-coil to the β-sheet region with processing. **e,** WAXS/XRD of compressed Lv18 with fitted (100), (120)/(200), (002) and (240)/(023) reflections and amorphous halo (dotted). **f,** Diffraction patterns of processed Lv18. **g,** FTIR β-sheet content versus XRD crystallinity index; dashed line, 1:1.

Fourier-transform infrared (FTIR) spectroscopy shows that the amide I band shifts progressively from a symmetric band centered at 1650 cm^−1^ in cast films towards the β-sheet region near 1620 cm^−1^ with processing (**Fig. 2b**). HFIP bands at 1100 and 1192 cm^−1^ present in cast films disappear after washing (**Supplementary Fig. 1**). Gaussian fitting of the Fourier self-deconvoluted amide I band^18^ (**Fig. 2c,d**; Methods) assigns the intermolecular β-sheet bands at ∼1612 and ∼1621 cm^−1^ that grow with each processing step, a constant intramolecular band at ∼1631 cm^−1^, and a 1697 cm^−1^ splitting band that appears only in compressed and methanol-treated films. Random coil (1645, 1650 cm^−1^) and α-helix (1660 cm^−1^) bands decrease correspondingly, whereas turns remain at 15–19% and a side-chain band at ∼1594 cm^−1^ (His, Tyr) is invariant. The β-sheet fraction increases from 38% (cast) to 54% (methanol) (**Supplementary Table 1**). Compressed Lv18 (48%) closely matches native *L. vulgaris* SRT (49%), showing that processing reproduces the native morphology; methanol drives crystallization beyond it.

We attribute the low crystallinity of cast films to residual HFIP, which kinetically traps chains in disordered conformations; once it is removed, charged histidines promote aggregation, and heat and pressure bring neighboring chains into register. The accessible window is bounded on both sides by the sequence: histidine-driven assembly prevents fully amorphous films (minimum ∼35% β-sheet), while Gly-rich segments, bulky side chains, and the proline residues that punctuate the sequence (known β-sheet breakers) limit crystallinity to ∼55–60%.

Wide-angle X-ray scattering (**Fig. 2e,f**) shows reflections at 2θ = 9.3°, 19.6° and 24.5° (*d* = 9.52, 4.53 and 3.64 Å) and a weak reflection at 41.1° (*d* = 2.2 Å), indexed to an orthorhombic β-sheet cell with *a* = 9.5 Å (hydrogen-bond direction), *b* = 10.2 Å (side-chain direction) and *c* = 7.3 Å (backbone), close to that of *Nephila clavipes* spider silk^19^. The absence of well-defined stacking reflections, together with bulky and charged residues (His, Thr) in the crystalline segments, suggests that the β-sheets are largely single-layered; no anisotropy was detected, indicating random crystallite orientation. The WAXS crystallinity index rises from 34.9% (cast) to 55.9% (methanol) and agrees with the FTIR β-sheet fraction (**Fig. 2g**, **Supplementary Table 2**). Scherrer analysis^20^ gives crystallites of ∼1.5 × 2 nm (hydrogen-bond × backbone direction), that is, 3–4 strands of ∼6 residues, consistent with the ∼10-residue crystal-forming segments, so each chain contributes to 1–1.5 crystallites. The hydrogen-bond dimension is constant except in methanol-treated films, where it roughly doubles (∼6 strands), consistent with lateral sheet association during solvent exchange; the backbone dimension grows from barely resolved (cast) to 2.7 nm (methanol) as processing incorporates adjacent residues into the sheets. Processing therefore changes both the crystalline fraction and the crystallite size—a distinction we return to in the Discussion.

### Glass transition of SRT proteins

Temperature-modulated differential scanning calorimetry (TMDSC) of films pre-annealed at 120 °C to remove absorbed water shows a step in the reversing heat flow between 160 and 200 °C, the glass transition of the amorphous phase, which occurs at a higher temperature in compressed than in cast Lv18 (**Fig. 3a**). No melting endotherm is observed before degradation begins at 200–210 °C: as in silk fibroin^2^, the β-sheet network melts above its degradation temperature. The specific reversing heat capacity (**Fig. 3b**) is identical for all films in the glassy state (*C*_p_^glassy^, *T* < 150 °C), but the step changes systematically with crystallinity in three ways: its height decreases, because fewer residues are mobile; it broadens, because β-sheet crystallites impose a distribution of constraints on the amorphous chains; and it shifts to higher temperature, because those constraints suppress chain mobility. This is the behavior of lamellar crystals in synthetic semicrystalline polymers^4^.

**Fig. 3.**
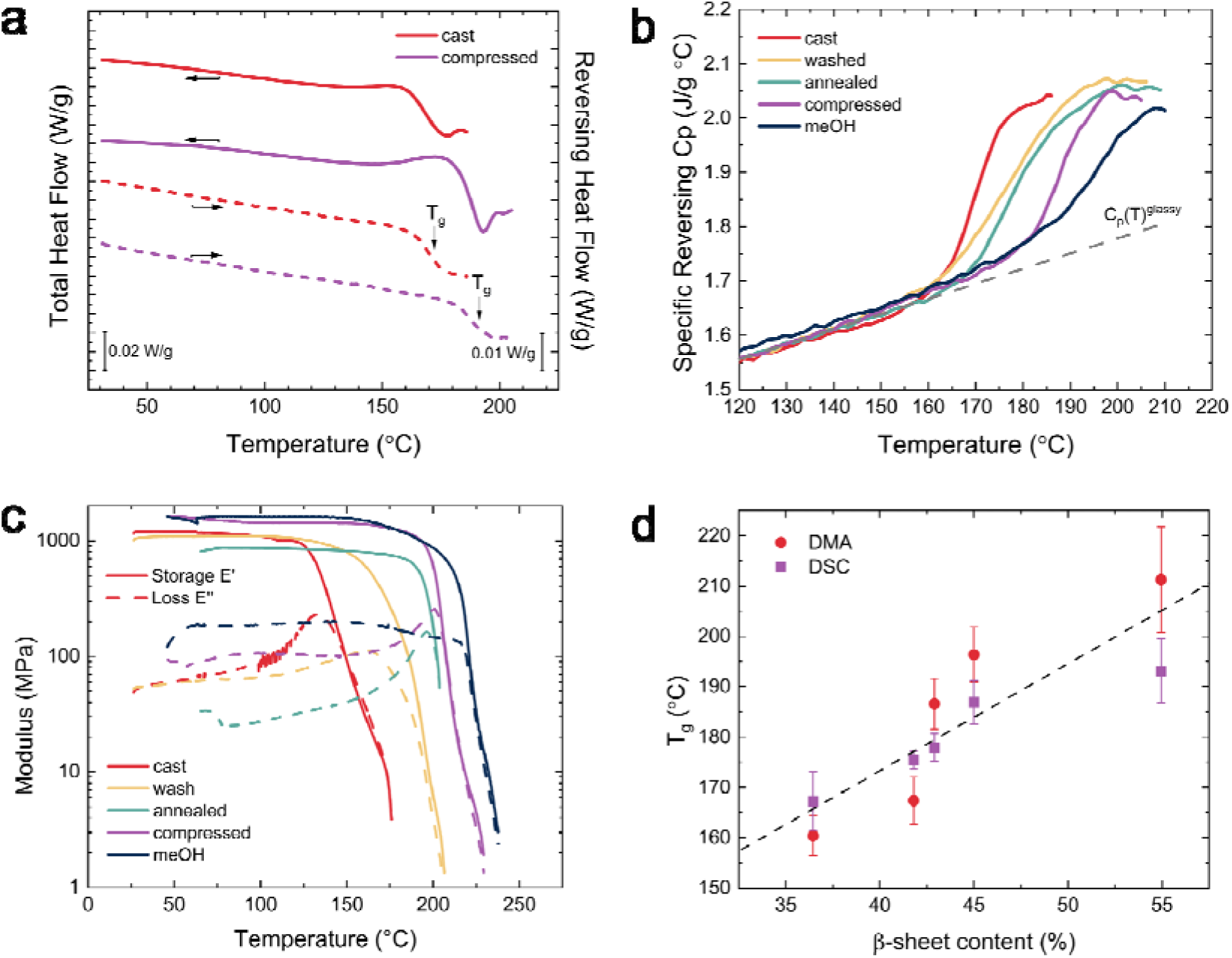
*T*_g_ and glassy modulus scale with β-sheet crystallinity. **a,** Total (solid) and reversing (dashed) heat flow of cast and compressed Lv18; the reversing step marks *T*_g_. **b,** Specific reversing heat capacity of processed Lv18; the step moves to higher temperature and decreases in magnitude with processing. Dashed grey line, extrapolated glassy *C*_p_. **c,** Storage (*E*′, solid) and loss (*E*″, dashed) moduli; both drop at *T*_g_. **d,** *T*_g_ from DMA (tan δ maximum) and DSC (reversing *C*_p_ midpoint) versus β-sheet content; dashed line, linear fit (equation (1)). At least three replicates were obtained for each measurement.

Dynamic mechanical analysis (DMA; **Fig. 3c**) shows storage moduli *E*′ of 1–2 GPa below *T*_g_ for all films, increasing with crystallinity. Glassy moduli are stable to 140 °C, and to ∼200 °C for compressed and methanol-treated films. That *E*′ does not rise beyond the gigapascal range, even though β-sheet crystals are expected to be an order of magnitude stiffer (∼16–36 GPa)^3^, indicates that the amorphous phase dominates the glassy response, consistent with unstacked, randomly oriented crystallites. The sub-gigapascal modulus of annealed films is attributed to drying cracks rather than to molecular structure.

*T*_g_ obtained from the tan δ maximum in DMA and from the reversing *C*_p_ step in TMDSC increases linearly with the β-sheet fraction χ_β_ over the full processing window (**Fig. 3d**): where χ_β_ is taken as the mean of the FTIR β-sheet fraction and the WAXS crystallinity index. *T*_g_ rises by ∼2.1 °C per percentage point of β-sheet, from ∼160 °C to ∼210 °C. The two techniques agree within error except in methanol-treated films, where the DMA value exceeds the calorimetric one by ∼18 °C, as expected for a mechanical probe at finite frequency of a transition that broadens with crystallinity. Equation (1) applies only within the window accessible to Lv18 (χ_β_ ≈ 0.35–0.60); outside it, the proximity of *T*_g_ to degradation (∼220 °C) prevents rubbery-state characterization of dry films.

### Glass transition Theory for SRT Proteins

To connect *T*_g_ to the protein network, we first need a criterion that links a structural quantity to the onset of relaxation. The link between fast motion and slow relaxation runs through a single observable, the mean-square displacement of a site about its mean position, □*u*^2^□. This quantity attenuates diffraction peaks through the Debye–Waller factor^21,22^ and directly measures how tightly each site is caged by its neighbors: an amorphous solid loses rigidity when the cage can no longer hold.

Hall and Wolynes made this derivation in their earlier work^13^. Working from a density-functional, aperiodic-crystal description of the glassy state, they related the structural relaxation time τ to the degree of vibrational localization, so that the slow escape of a site from its cage is governed by how far it rattles while trapped:

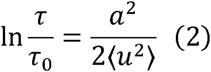

where *a* is the critical escape distance, and τ_0_ is an attempt time (see the derivation in Supplementary Information). Temperature does not appear explicitly; it enters only through □*u*^2^□, so the amplitude of the fast vibration alone fixes the slow relaxation time, and the glass transition follows without any separate melting-type criterion.

The relation has roots in two older traditions. Its exponential, activated form descends from the stochastic theory of Brownian motion—the Langevin equation and its Fokker–Planck counterpart^23,24^, closed by Kramers’ treatment of escape over a barrier^25^—and from the phenomenology of reaction rates, the empirical law of Arrhenius^26^ and the transition-state theory of Eyring^27^. In the cage picture these combine cleanly: the Fokker–Planck steady state gives □*u*^2^□= *k*_B_*T*/*k* for a harmonic spring of stiffness *k*, while the Kramers barrier is the elastic cost of stretching that spring to the escape distance, *ka*^2^/2. Substituting one into the other cancels the stiffness and one factor of temperature, leaving equation (2); the full derivation is given in Supplementary Information. Buchenau and Zorn confirmed the resulting correlation between fast displacement and slow relaxation directly by neutron scattering^28^, and the same physics underlies the elastic, or shoving, models of the glass transition, in which the activation barrier is set by the short-time shear modulus^29,30^.

We define *T*_g_ directly from equation (2) as the temperature at which τ reaches the laboratory time scale, τ(*T*_g_) = τ_g_ ≈ 100 s. The mobile residues then satisfy

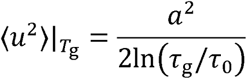

so the displacement at *T*_g_ is not an adjustable threshold but is fixed by the separation of time scales: for τ_0_ ≈ 10^−13^ s, ln(τ_g_/τ_0_) ≈ 35 and the root-mean-square displacement at *T*_g_ is about 0.12*a*. Because the time scales enter only logarithmically, the threshold is insensitive to the precise values of τ_0_ and τ_g_.

### Gaussian Network Model (GNM) of SRT

The second ingredient supplies □*u*^2^□ from coordinates. Tirion showed that the large-amplitude motions of a folded structure are captured by a single-parameter harmonic potential connecting all neighboring sites, dispensing with detailed force fields^15^. GNM^16,17^ reproduces crystallographic temperature factors across a wide range of structures from coordinates alone^16^. We represent the protein material in the same way. Each residue is reduced to a node, and residues within a cutoff distance are joined by identical harmonic springs of constant γ. The contact topology is captured by the *N* × *N* Kirchhoff (contact-Laplacian) matrix Γ, whose off-diagonal entries are −1 for residues in contact and whose diagonal entries equal the number of contacts of each residue. Diagonalising Γ = **U**Λ**U**^T^ gives eigenvalues λ_k_, the stiffness of each mode, and eigenvectors **u**_k_, the mode shapes. By equipartition the mean-square fluctuation of residue *i* is

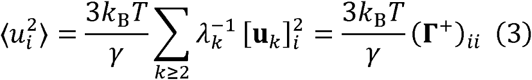

where Γ^+^ is the pseudo-inverse of Γ with the rigid-translation zero mode removed. The 1/λ_k_ weighting means that the soft, collective low-frequency modes dominate the fluctuation—the same modes that set the compliance of the network. Because Γ is read directly from a structure, a set of structures spanning different degrees of crystallinity yields a corresponding set of fluctuation fields, and the cutoff that defines a contact becomes a controllable parameter of the connectivity rather than a hidden assumption.

Combining equations (2) and (3) completes the predictive chain (see Supplementary Information): the GNM furnishes □*u*^2^□ for each residue, the localization relation converts it into a relaxation time, and *T*_g_ is the temperature at which the mean relaxation time of the mobile residues reaches τ_g_. Defining the compliance μ as the mean of (Γ^+^)_ii_ over the mobile residues gives the master relation

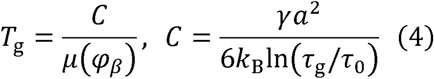

where φ_β_ is the fraction of residues in β-sheets, identified with the measured χ_β_. All microscopic quantities—spring constant, escape distance and the ratio of time scales—collapse into the single constant *C*, while the structural dependence lives entirely in the compliance μ, read directly from the contact matrix. Predicting *T*_g_ therefore becomes an eigenvalue problem; no fitted fragility or velocity exponent is required, and the activated escape enters only through the weakly varying logarithm in *C*. The physical content is monotonic: a stiffer, better-connected network (small μ) has a high *T*_g_, and a floppier network (large μ) a low *T*_g_. Because *C* sets only the absolute temperature scale, the predicted trends and differences between structures are more robust than the exact temperatures.

A harmonic network with a temperature-independent γ gives, through equation (2), a purely Arrhenius relaxation time, ln(τ/τ_0_) = γ*a*^2^/(6*k*_B_*T*μ). The super-Arrhenius slowing of a real glass requires the stiffness to soften on approach to the transition, in the spirit of the cage of random first-order transition theory and of the shear modulus of the elastic models^29,31^. At a fixed laboratory time scale, however, only the value of γ at *T*_g_ enters equation (4), so in the present dry-state calibration the softening is absorbed into an effective γ and hence into *C*.

Crystallinity enters the calculations through network connectivity. β-sheet residues are more highly coordinated than coil residues, so the mean coordination □*z□* = *z*_a_ + (*z*_c_ − *z*_a_)φ_β_ rises linearly with crystallinity. In the well-connected effective-medium limit the compliance follows μ ≈ *k*_0_/(□*z□* − *z*_0_), and equation (4) becomes

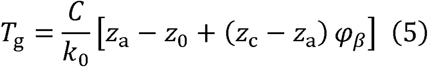

*T*_g_ is therefore linear in β-sheet content. This explains why simple linear *T*_g_–crystallinity fits such as equation (1) work in practice: the empirical straight line is the mean-coordination limit of the GNM, analogous to constraint counting in network glasses^32^, with a mild upward curvature contributed by the exact spectrum. Coarse-grained networks built at varying crystallinity and diagonalized directly confirm this scaling.

### Molecular dynamics of β-sheet content and stiffness of the network

The model rests on one structural premise that β-sheet formation lowers the compliance μ of the network, and with it the residue fluctuations that control cage escape. To test this premise before calibrating the model against the calorimetric data (next section), we heated nine eight-chain assemblies in molecular dynamics and followed the backbone mean-square fluctuation □*u*^2^□ from 300 to 600 K in 25 K steps (**Fig. 4a**; supplementary information). The assemblies form the MG:SRT series, labeled *n*MG for *n* amorphous-globule chains among the eight, from the fully crystalline SRT assembly (0MG, 65.2% static β-sheet) to the fully amorphous one (8MG, 11.6%) (**Fig. 4d**).

**Fig. 4.**
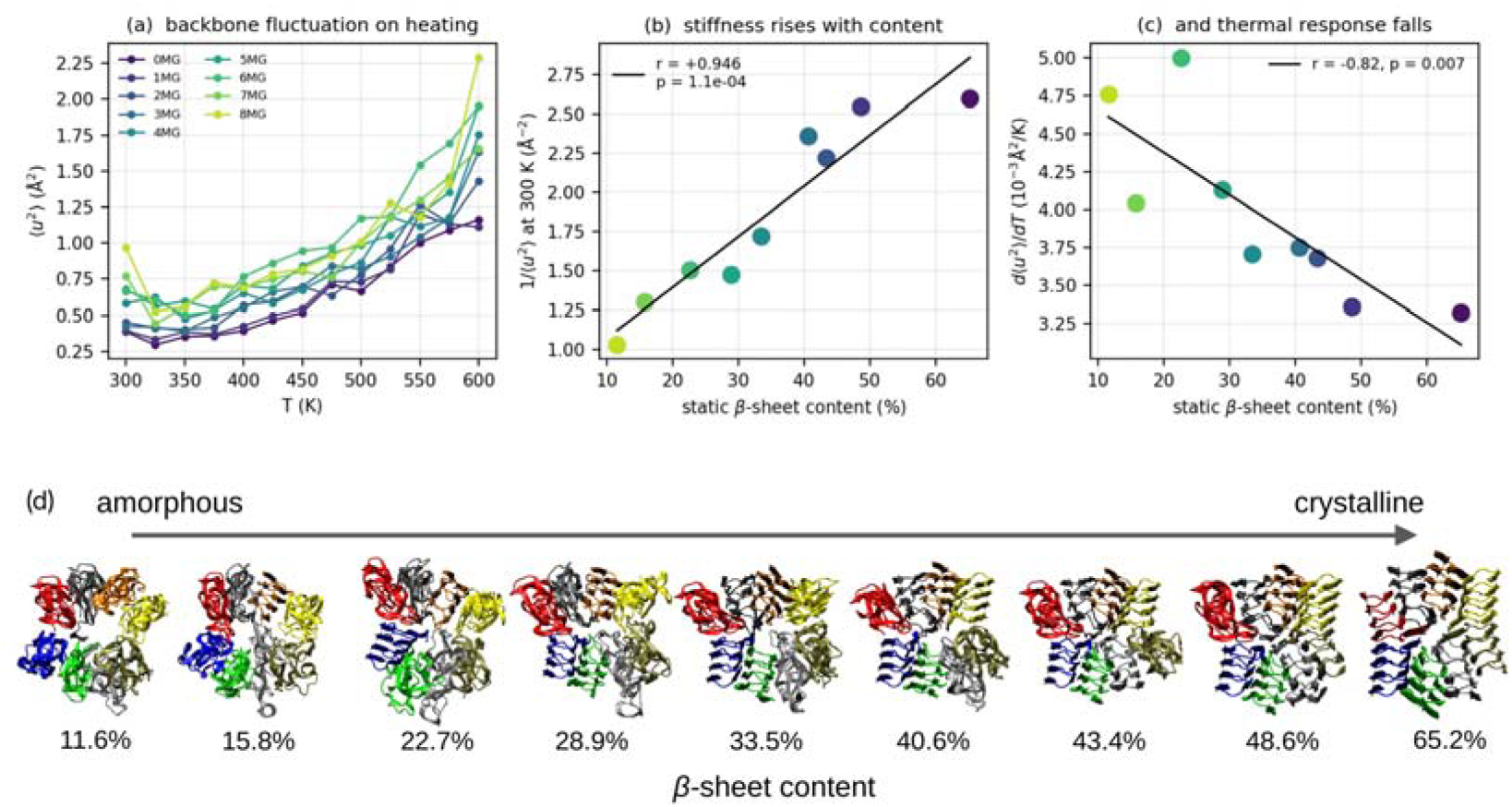
Molecular dynamics of tandem-repeat assemblies: β-sheet content stiffens the network and suppresses thermal fluctuations. **a,** Backbone mean-square fluctuation ⟨*u*^2^⟩ of eight-chain assemblies on heating from 300 to 600 K. *n*MG denotes an assembly in which *n* of the eight chains are amorphous-globule (MG) chains and the remainder crystalline tandem-repeat (TRn4) chains. **b,** Inverse fluctuation 1/⟨*u*^2^⟩ at 300 K versus static (DSSP) β-sheet content; line, linear fit (Pearson *r* = 0.946, *P* = 1.1 × 10^−4^). **c,** Thermal response d⟨*u*^2^⟩/d*T* versus static β-sheet content; line, linear fit (*r* = −0.82, *P* = 0.007). Colors in **b** and **c** as in **a**. **d,** Snapshots of the nine assemblies ordered from amorphous (8MG, 11.6% β-sheet) to crystalline (0MG, 65.2%), with each chain in a different color.

Above 350 K, □*u*^2^□ grows with temperature in every assembly, almost linearly at first and with upward curvature above ∼500 K, the anharmonic softening expected on approach to cage escape. The growth is ordered by crystallinity: at 600 K, □*u*^2^□ reaches ∼1.1 Å^2^ in the two most crystalline assemblies (0MG, 1MG) but ∼2.3 Å^2^ in the least crystalline (8MG).

Two measures of network stiffness taken from these trajectories track the static β-sheet content (**Fig. 4b,c**). The inverse fluctuation at 300 K, which by equation (3) measures the effective cage stiffness, 1/□*u*^2^□ = γ/(3*k*_B_*T*μ), rises linearly from ∼1.0 to ∼2.6 Å^−2^ across the series (Pearson *r* = 0.946, *P* = 1.1 × 10^−4^, *n* = 9). The thermal response d □*u*^2^□ /d*T*, which for the harmonic network equals 3*k*_B_μ/γ, falls from ∼4.6 × 10^−3^ to ∼3.1 × 10^−3^ Å^2^ K^−1^ along the fitted line (*r* = −0.82, *P* = 0.007). Both trends match what the GNM requires. Higher β-sheet content lowers μ, and in the mean-coordination limit 1/μ is linear in φ_β_ (equation (5)), which gives the linear rise in Fig. 4b. The scatter is larger in Fig. 4c, as expected for a slope estimated from a single heating run per assembly. Because the same compliance sets *T*_g_ through equation (4), so that at fixed γ and *a* the glass transition scales as *T*_g_□ (d□ *u*^2^□ /d*T*)^−1^, the simulations confirm the sign and approximate linearity of the predicted *T*_g_–crystallinity dependence without using the measured *T*_g_ data.

### Comparing theoretical and experimental glass transitions of SRT

The constant *C* was fixed by fitting equation (4) to the dry Lv18 *T*_g_ data (*T*_g_ versus β-sheet content from DMA and DSC; Fig. 3d). One amplitude and a β-sheet/coil coordination ratio *z*_c_/*z*_a_ = 1.5 reproduce both probes within their error bars, with a root-mean-square error (RMSE) of 8.1 K for the exact spectrum (Supplementary Information). The fitted ratio has a direct physical reading: β-sheet residues are ∼50% more coordinated than coil residues, and it is exactly this extra connectivity that stiffens the collective modes and raises *T*_g_. The GNM reproduces the material’s own empirical linear fit and adds the mild curvature expected from the exact spectrum.

The classical Fox and Gordon–Taylor mixing rules^10,11^ treat the protein as a two-phase blend of a high-*T*_g_ β-sheet component (*T*_c_) and a low-*T*_g_ amorphous component (*T*_a_), with crystallinity as the composition variable (in kelvin):

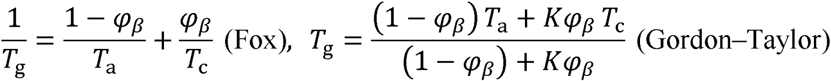

Fitted to the same data, all three models are statistically indistinguishable inside the data window, with RMSE of 7.4 K (Fox), 6.9 K (Gordon–Taylor) and 7.3 K (GNM, mean-coordination form, equation (5)) (**Fig. 5**). They diverge only on extrapolation: Fox tracks the GNM almost exactly, whereas Gordon–Taylor over-bends at low crystallinity because its extra parameter (*K* = 6.0) is unconstrained by the narrow data range.

**Fig. 5.**
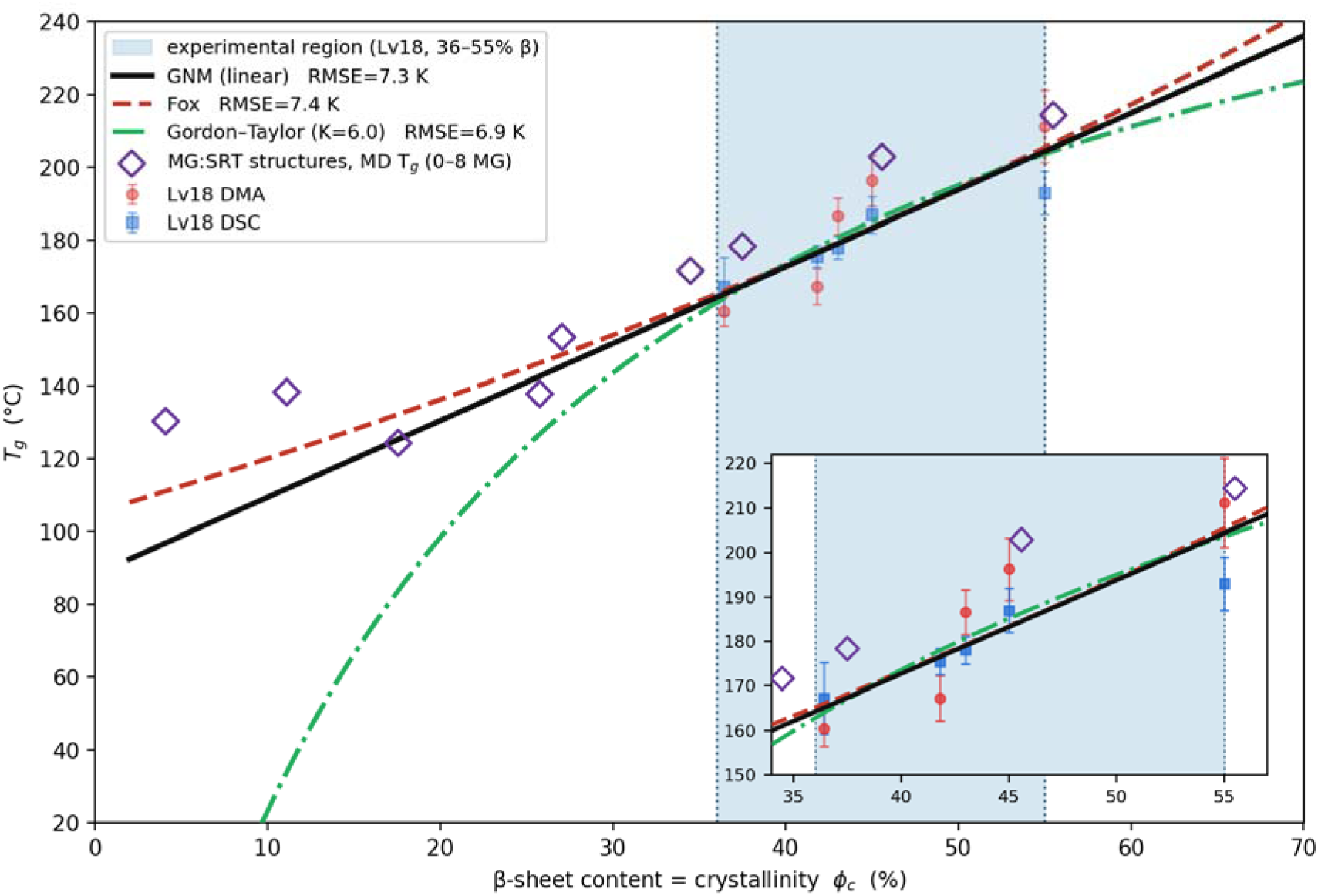
Classical mixing rules versus the GNM. Fox (red dashed), Gordon–Taylor (green dash-dot, *K* = 6.0) and GNM (black, mean-coordination form), all fitted to Lv18 DMA (circles) and DSC (squares) data within the calibration range (shaded, 36–55% β-sheet). The three are almost identical where data exist; Fox and the GNM remain well-behaved on extrapolation, whereas Gordon–Taylor over-bends. Open diamonds, atomistic simulation of SRT structures placed by their DSSP crystallinity.

The essential difference between the approaches is conceptual rather than statistical. Fox and Gordon–Taylor are empirical rules that require the pure-phase *T*_g_ values as inputs—neither of which is measurable for a β-sheet protein—and say nothing about why β-sheets raise *T*_g_. The GNM derives the same relation from a mechanism, namely that forming a β-sheet adds contacts that stiffen the collective modes and so lower the vibrational amplitude that controls cage escape, and it needs only the contact map plus one constant.

### Comparing theoretical and simulation glass transitions of SRT

For each atomistic model, we assigned β-sheet content from the coordinates using the DSSP hydrogen-bond definition^33^, which captures the inter-chain sheets that form between the eight chains of these assemblies, and then obtained T_g_ from the calibrated relation (see Supplementary Figure S2). In a controlled series (MG: SRT) in which amorphous-globule (MG) chains are progressively exchanged for crystalline SRT chains, the DSSP β-sheet content rises monotonically from 15% to 49% and the predicted *T*_g_ from ∼120 °C to 191 °C; two reference structures bracket the series, a highly ordered eight-replica SRT assembly (*T*_g_ ≈ 224 °C) and a strongly disordered model (*T*_g_ ≈ 111 °C) (open diamonds, **Fig. 5**). Points below the calibration window are extrapolations with correspondingly larger uncertainty.

DSSP β-sheet content carries a few percentage points of run-to-run sampling noise, but the two-phase *T*_g_ is constructed from chain fractions and fluctuations rather than from the noisy β-sheet assignment, and is therefore robust to it. In Fig. 5, the atomistic structures are placed on the GNM line by their DSSP crystallinity, but Fig. 4 tests the structural input (compliance, supplementary figure S3) independently and therefore provides an MD-derived *T*_g_ per structure.

## Discussion

Our results show that, in a semicrystalline protein, the glass transition is set by how the amorphous chains are connected rather than simply by how much crystal there is. Composition-based mixing rules and the GNM fit the Lv18 data equally well, but for different reasons. The mixing rules interpolate between two phases whose pure glass transitions are unmeasurable; the GNM obtains the same linear dependence as the mean-coordination limit of a network in which each β-sheet residue carries about 50% more contacts than a coil residue. The two views coincide when crystallites are small, randomly oriented, and uniformly distributed, as in Lv18, and they should separate when connectivity varies at fixed composition. Lv18 already hints at such a test: methanol-treated films contain crystallites about twice as wide as all other conditions (Supplementary Table 2), and although the mean-coordination limit depends only on φ_β_, the exact spectrum depends on how contacts are distributed among crystallites, so the GNM predicts a measurable *T*_g_ shift between films of equal crystallinity but different crystallite size—an effect to which composition rules are blind. However, our molecular assemblies and simulations cannot test this. All nine contain eight chains of equal length and differ only in how many are crystalline, so crystalline fraction and crystallite size move together. Separating them would require assemblies of the same composition in which the crystalline chains are clustered rather than dispersed, which changes the bridge length at fixed φβ, or films matched in χβ but made by different processing routes.

A second regime where the two views should part is low crystallinity. Below the measured window, where a mixing rule has no reason to hold, the exact network spectrum is expected to depart from the linear law once crystalline domains cease to form a connected network and no longer pin the amorphous chains between them, a rigidity-percolation threshold that the mean-coordination form, and any composition rule, smooths over.

The same picture places protein materials alongside synthetic physically cross-linked networks. β-sheet crystallites play the role of the hard domains in thermoplastic elastomers or the lamellae in semicrystalline polymers: they raise *T*_g_ by adding contacts that pin the amorphous chains, broaden the transition by distributing constraints, and reduce the mobile heat capacity^4,34^. What is particular to proteins is that the architecture is written in the sequence: the lengths of the crystal-forming and amorphous blocks set the accessible range of connectivity and hence of *T*_g_, and processing chooses a position within that range. For Lv18 this window, 35–60% crystallinity, corresponds to *T*_g_ between ∼160 and ∼210 °C.

The model has clear limits. It is harmonic and isotropic, with a single spring constant for all contacts, so it describes the onset of large-amplitude motion but not the anharmonic relaxation above *T*_g_. The kinetic character of the glass transition enters only through the logarithm ln(τ_g_/τ_0_) in *C*, which makes the predicted *T*_g_ weakly rate-dependent but leaves physical aging^35^ and the temperature-dependent softening of the stiffness outside the present calibration. The model is formulated for the dry state: water, which strongly plasticizes protein glasses, is not represented, so hydrated *T*_g_ lies outside its present scope. The molecular dynamics samples □*u*^2^□ on nanosecond time scales, so it probes the cage stiffness rather than the structural relaxation itself, which enters only through equation (2). Crystallinity estimates depend on the secondary-structure method, and DSSP assignments of atomistic structures carry some sampling noise. The amorphous phase is treated as a uniform coil, whereas FTIR shows that 10–14% α-helix and 15–19% turns persist in it (Supplementary Table 1); assigning these residues distinct coordinations is a natural refinement.

Because the GNM spectrum is a complete description of harmonic dynamics, the same contact graph that yields *T*_g_ also yields the vibrational density of states, and hence the heat capacity, and—through the Allen–Feldman diffuson formalism^36^—the thermal conductivity of the disordered network. More broadly, a rule that predicts a bulk transition from a contact map makes T_g_ a design variable: set the target processing temperature, select the sequence architecture and processing conditions that provide the required connectivity, and verify the result with a single measurement.

## Methods

### Materials

Hexafluoroisopropanol (HFIP) and methanol were obtained from Sigma-Aldrich. Native *L. vulgaris* SRT was extracted as described previously^8^.

### Recombinant protein expression and purification

The production route is summarized in **Fig. 1a**. The Lv18 gene was codon-optimized, cloned into a vector, and expressed in *E. coli* strain BL21(DE3) in broth medium and induced with IPTG. Protein was purified by solvent exchange as described earlier^7^ and lyophilized. Purity (90%) was determined by SDS–PAGE densitometry, and the yield was 50 mg L^−1^. At least three independent protein batches were used. The sequence reported in this paper has been deposited in the National Center for Biotechnology Information BioProject database (www.ncbi.nlm.nih.gov/bioproject/; accession no. PRJNA320263).

### SRT film processing

Lyophilized Lv18 was dissolved in HFIP at 50 mg mL^−1^ and cast into a 1×1 cm PDMS mold, then dried at room temperature overnight (cast). Films were subsequently immersed in deionized water for 2 hours (wash), in water at 70 °C for 2 hours (annealed), compression-molded in the hydrated state at 70 °C and 1 MPa for 2 minutes (compressed), and immersed in methanol for 24 h (MeOH). Each step was applied to films from the preceding step. Before characterization, films were dried and stored at room temperature overnight to standardize thermal history (physical aging).

### FTIR spectroscopy

Spectra were recorded in a Thermo Scientific Nicolet 6700 FT-IR spectrometer under attenuated total reflection (ATR) mode on from 4000 to 400 cm^−1^ with 4 cm^−1^ resolution (256 scans per measurements). The amide I region (1580–1720 cm^−1^) was Fourier self-deconvoluted (25 cm^−1^bandwidth) and fitted with Gaussian bands at positions fixed within ±1 cm^−1^ of the assignments in Supplementary Table 1^2,18^. Secondary-structure fractions are band-area ratios, with a maximum error of ±2%.

### X-ray diffraction

WAXS/XRD patterns were collected on a Rigaku DMAX-Rapid II Microdiffractometer with Cu Kα radiation (λ = 1.5418 Å) over 2θ = 3–50°. After Lorentz correction and background subtraction, crystalline reflections and the amorphous halo were fitted with Gaussian functions; the crystallinity index is the crystalline-to-total area ratio. Crystallite sizes were obtained from the Scherrer equation^20^, β(2θ) = *K*_S_λ/(*L* cos θ), where β is the integral breadth, with *K*_S_ = 0.9 after correction for instrumental broadening; the (200)/(120) and (002) reflections give the hydrogen-bond and backbone dimensions, respectively.

### Temperature-modulated differential scanning calorimetry (TM-DSC)

TMDSC was performed on a TA Instruments Q200 DSC instrument with 10 mg sample mass in Tzero aluminum pans under nitrogen. Heat capacity was calibrated with sapphire. Samples were first held at 100 °C for 30 minutes to remove absorbed water and cooled to room temperature before the experiment. Samples were heated at 2 °C min^−1^ with a modulation of ±0.318 °C every 60 seconds from 25 °C to 210 °C (onset of thermal degradation). *T*_g_ is calculated as the midpoint of the reversing *C*_p_ step.

### Dynamic mechanical analysis

DMA was performed in tension on a TA 800Q DMA instrument in film tension mode using film strips (15 mm × 2.5 mm × 0.2 mm) at 1 Hz and 2 µm strain, heated at 2 °C min^−1^. *T*_g_ is calculated as the temperature of maximum tan δ = *E*″/*E*′.

### Gaussian network model

Coarse-grained networks were constructed with one node per residue; crystalline and amorphous residues were assigned coordinations *z*_c_ and *z*_a_, and residue pairs within a 7 Å cutoff were connected by isotropic springs of equal stiffness γ. The protein structure was generated using AlphaFold 3. The Kirchhoff matrix Γ was diagonalized numerically; its pseudo-inverse Γ^+^ was formed after removal of the zero mode, and μ was computed as the mean of (Γ^+^)_ii_ over mobile residues. Equation (4) was fitted to the combined dry DMA and DSC data by weighted least squares with *C* and *z*_c_/*z*_a_ as free parameters (best fit *z*_c_/*z*_a_ = 1.5 (*z*_c_ = 6, *z*_a_ = 4), *C* = 131, RMSE = 8.1 K, reduced χ^2^ = 2.30). Fox and Gordon–Taylor equations were fitted in kelvin to the same data. For atomistic structures, β-sheet content was assigned with DSSP^33^.

## Data availability

The Lv18 sequence and plasmid are available from Demirel Lab at Penn State.

## Code availability

GNM code and fitting scripts are available at https://github.com/melikcdemirel/GNM. Simulation input files and trajectories, the derived datasets, and all analysis code are deposited at Zenodo under DOI 10.5281/zenodo.24722564

## Acknowledgements

The authors were partially supported by the Army Research Office under Grant W911NF-16-1-0019 and the Huck Life Sciences of the Pennsylvania State University.

## Author contributions

M.C.D. conceived the idea and supervised the research. MCD developed the GNM model and related derivations. A.P.F. performed characterization measurements, processed the protein films, conducted WAXS, DSC, DMA, and FTIR measurements, and analyzed the data. H.J. worked on cloning, recombinant expression, and protein purification of SRT. TFG performed molecular dynamics simulations and analyzed the results. All authors contributed to writing and revising the manuscript and agreed on the final content.

